# Cell-type-specific mitochondrial proteomes and exceptional mtDNA longevity in the adult mouse brain

**DOI:** 10.64898/2026.12.10.773132

**Authors:** Ewa Bomba-Warczak, Molly Healey, Nalini Rao, Yufeng Zhou, Benjamin C. Owen, Fernando Tobias, SangEun Yeom, Jeffrey N. Savas

## Abstract

Mitochondria are functionally diverse organelles, yet how their protein composition and turnover dynamics vary across cell types in the adult brain remains poorly understood. Here, we used MitoTag-based immunocapture to selectively isolate cell-type-specific mitochondria from neurons, microglia, astrocytes, and oligodendrocytes of the mouse brain and characterized their proteomes by mass spectrometry-based proteomics. Comparison with a whole-brain mitochondrial reference revealed that each cell type harbors a biochemically distinct mitochondrial proteome. Microglial mitochondria were broadly enriched in oxidative phosphorylation (OxPhos) components, antioxidant enzymes, and immunometabolic signaling proteins. Astrocytic mitochondria were enriched in lipid biosynthetic and one-carbon metabolic machinery but depleted in mitochondrial translation machinery. Neuronal mitochondria were enriched in fission regulators and peroxisomal interaction partners, whereas oligodendrocyte mitochondria exhibited broad depletion of OxPhos and mitochondrial gene expression machinery. Combining cell-type-specific mitochondrial immunocapture with in vivo ¹⁵N metabolic labeling revealed differences in mitochondrial protein persistence across neuronal and glial lineages, with detectable long-lived pools of proteins associated with mitochondrial genome organization. Motivated by our previous findings on the persistence of nucleoid-associated proteins in neurons, we next asked whether the mitochondrial genome itself is long-lived. Using nucleoside-level ¹⁵N stable isotope tracing, we found that after four months of continuous labeling, fully ¹⁵N-labeled deoxyribonucleosides only accounted for 2.3-7.6% mtDNA-derived nucleosides in neurons, astrocytes, and oligodendrocytes. A ten-month isotope chase yielded a model-estimated whole-brain mtDNA half-life of approximately 26-31 months, substantially longer than historical radiolabel estimates, and a half-life of approximately 7-8 months for the slower phase of liver mtDNA replacement. These findings establish divergent mitochondrial identities across brain cell types and reveal that the mitochondrial genome in the adult brain is among the most long lasting macromolecules in mammalian brains.

## INTRODUCTION

Mitochondria are the primary source of ATP in neurons and are essential for synaptic transmission, calcium buffering, and the production of reactive oxygen species that underlie cell signaling and molecular damage^1–3^. Neurons, astrocytes, oligodendrocytes, and microglia have distinct energetic demands, metabolic substrate preferences, and roles in inflammatory signaling, suggesting that their mitochondria are specialized to support cell-type-specific functions. Transcriptomic studies have established distinct gene expression profiles across brain cell types, while cell-type-specific mitochondrial isolation has revealed differences in mitochondrial proteome composition between cerebellar neurons and astrocytes^4–6^.

A major challenge in studying mitochondrial heterogeneity has been the isolation of mitochondria from defined cell populations within complex tissues. Conventional brain homogenization yields a mixed mitochondrial population that can obscure cell-type-specific signatures. Proximity labeling and immunocapture approaches have enabled mitochondrial profiling in cultured cells, while genetically encoded tags have facilitated the selective isolation of mitochondria from defined cell populations in vivo ^6–9^.Understanding cell-type-specific mitochondrial molecular composition of has important implications for neurological disease. Mutations in mitochondrial proteins often produce cell-type-selective pathology, suggesting that intrinsic differences in mitochondrial proteomes may contribute to selective vulnerability. Moreover, mitochondrial dysfunction in specific glial populations has been implicated in neuroinflammation, demyelination, and synaptic failure ^10–13^.

Beyond the proteome composition, another fundamental aspect of brain mitochondrial biology remains poorly understood: the lifetimes of mitochondria and their molecular constituents. Long-lived proteins (LLPs), which persist for months without replacement, have emerged as important components of brain proteostasis. Although LLPs may help maintain the structural and functional integrity of protein complexes in postmitotic neurons, their prolonged lifetimes may also render them susceptible to the accumulation of molecular damage during aging ^14–19^. We previously identified a subset of mitochondrial proteins, including components of the mitochondrial nucleoid and electron transport chain, that persist in the mouse brain for at least four months, establishing a class of mitochondrial long-lived proteins (mt-LLPs) ^17,18^. However, whether the mitochondrial genome itself exhibits similarly longevity and whether its persistence varies across brain cell types remained unknown. To address these gaps, we used MitoTag mice: a Rosa26-LSL-GFP-OMM transgenic line ^6^, crossed to four established Cre driver lines (Syn1-Cre, Cx3CR1-Cre, GFAP-Cre, Olig2-Cre) which targets GFP to the outer mitochondrial membrane (OMM) in neurons, microglia, astrocytes, or oligodendrocytes, respectively. Anti-GFP-based immunocapture from brain homogenates enabled the selective isolation of cell-type-specific mitochondria for label-free quantitative proteomic analysis, with anti-TOM22 immunocapture of whole-brain mitochondria serving as a cell-type-agnostic reference. Using this approach, we identified hundreds of mitochondrial proteins that were differentially abundant across cell types, revealing distinct mitochondrial proteomes that reflect the metabolic and immunological specialization of each major brain cell type. We extended this approach by combining cell-type-specific immunocapture with four-month-long continuous whole-animal ¹⁵N labeling to measure the in vivo longevity of mitochondrial proteins across neuronal and glial lineages, revealing that protein lifetimes differ substantially between cell types and correlate with their metabolic identities^20^. The persistence of nucleoid-associated proteins prompted us to investigate whether mitochondrial DNA (mtDNA) is similarly long-lived. We combined cell-type-specific mitochondrial immunocapture with nucleoside-level mass spectrometry (MS) to quantify mtDNA synthesis in neurons, astrocytes, and oligodendrocytes. In parallel, we employed a born-heavy isotope-chase strategy to determine mtDNA half-lives in brain and liver over a ten-month period. Together, these findings provide a comprehensive molecular portrait of brain mitochondrial at cell-type resolution and establish mtDNA as one of the longest-lived macromolecules in adult mouse brain.

## RESULTS

### MitoTag immunopurification enables cell-type-specific isolation of brain mitochondria

To isolate mitochondria from defined brain cell types, we crossed MitoTag mice (Rosa26-LSL-GFP-OMM ^6^) to Syn1-Cre (neurons), GFAP-Cre (astrocytes), Cx3CR1-Cre (microglia), and Olig2-Cre (oligodendrocytes) driver lines (**Fig. 1A**). Double-transgenic offspring expressing both the Cre recombinase and the GFP-OMM allele were generated and brain tissues were collected at 5 months of age. In these mice, GFP is constitutively expressed on the outer mitochondrial membrane of cells that have undergone Cre-mediated recombination, enabling selective immunopurification of mitochondria from defined cell lineages directly from whole-brain homogenates using anti-GFP magnetic beads.

**Fig. 1.**
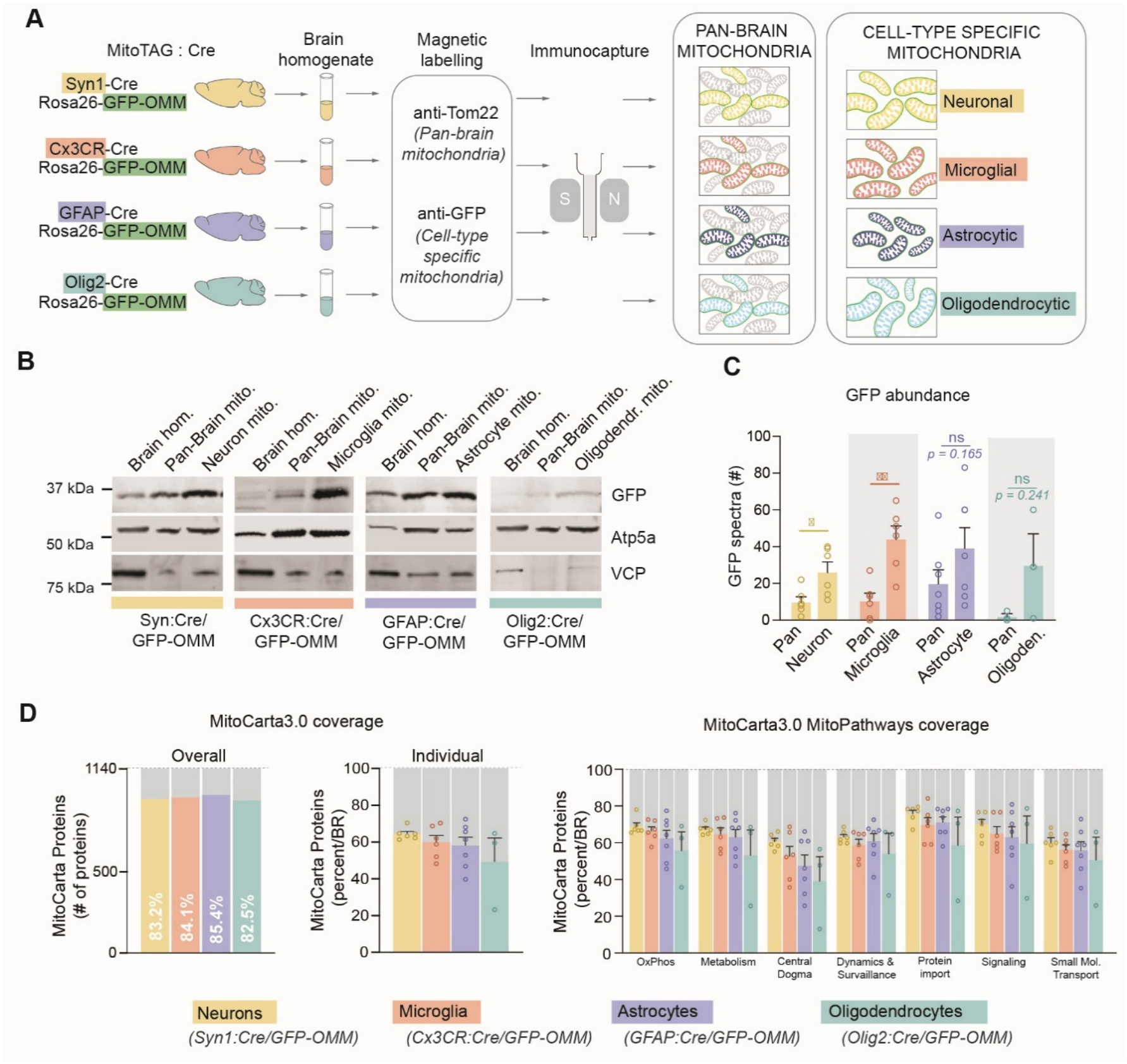
MitoTag-based immunocapture enables cell-type-specific isolation of mitochondria from the mouse brain. **(A)** Schematic of the MitoTag immunocapture strategy. MitoTag mice (Rosa26-LSL-GFP-OMM) were crossed to Syn1-Cre (neurons), Cx3CR1-Cre (microglia), GFAP-Cre (astrocytes), or Olig2-Cre (oligodendrocytes) driver lines. In double-transgenic offspring, GFP is expressed on the outer mitochondrial membrane of cells that have undergone Cre-mediated recombination. Brain homogenates from 5-month-old animals were divided and processed in parallel by anti-TOM22 immunocapture (TOM22-IC) to obtain a whole-brain mitochondrial reference (Pan-brain mito) and anti-GFP immunocapture (GFP-IC) to selectively isolate cell-type-specific mitochondria. **(B)** Western blot validation of the immunocaptured material. ATP5a (mitochondrial marker) is detected in both TOM22-IC and GFP-IC eluates; GFP signal is enriched in GFP-IC; VCP (cytosolic marker) confirms limited contamination in both fractions. **(C)** GFP peptide abundance (MS/MS spectral counts) in TOM22-IC versus GFP-IC eluates across MitoTag lines. Each point represents an individual mouse. GFP is significantly more abundant in GFP-IC relative to TOM22-IC in Cx3CR1-Cre (p < 0.01), Syn1-Cre (p < 0.05), and with a trend in GFAP-Cre (p < 0.01) and Olig2-Cre mice. Statistics: paired t-test, n = 6 (Syn1-Cre), 6 (Cx3CR1-Cre), 7 (GFAP-Cre), 3 (Olig2-Cre). **(D)** MitoCarta 3.0 analysis of the proteomic datasets showing mitochondrial protein coverage and pathway-specific enrichment in GFP-IC fractions.*(left)* Percentage of MitoCarta 3.0 proteins detected per mouse (≥ 2 replicates filter), shown per mouse grouped by cell type. *(middle)* Mean coverage per major MitoPathway category per cell type. *(right)* Mean GFP-IC/TOM22-IC log₂ fold change per MitoPathway category with significance of deviation from zero. Statistics: one-sample t-test against null of zero; *p < 0.05, **p < 0.01, ***p < 0.001, ****p < 0.0001; ns, not significant.

Brain homogenates were divided into two fractions and processed in parallel using anti-TOM22 immunocapture (TOM22-IC) to obtain whole-brain mitochondrial reference and anti-GFP immunocapture (GFP-IC) to selectively isolate mitochondria from GFP-OMM-expressing cells; **Fig. 1A**). Western blot confirmed the presence of the mitochondrial marker ATP5a in both TOM22-IC and GFP-IC material, whereas GFP was strongly enriched in GFP-IC eluates. VCP served as a control (**Fig. 1B**). To validate enrichment of GFP-tagged mitochondria quantitatively, we compared GFP peptide abundance by liquid chromatography–tandem mass spectrometry (LC-MS/MS) . GFP spectral counts were significantly higher in GFP-IC relative to TOM22-IC in Cx3CR1-Cre (p < 0.01) and Syn1-Cre (p < 0.05), with a trend in GFAP-Cre (p < 0.01), and Olig2-Cre mice (**Fig. 1C, Supplementary Table 1**), consistent with the selective recovery of GFP-tagged mitochondria previously reported for this system^6,21,22^. Analysis of the LC-MS/MS datasets using MitoCarta 3.0 ^23^ revealed high and consistent mitochondrial proteome coverage across GFP-IC fractions from most cell types (**Fig. 1D**). Using a stringent filter requiring protein detection in at least two replicates, we identified 59–84% of the 1,140 MitoCarta proteins in the GFP-IC material across cell types (GFAP: 84 ± 1.7%; Syn1: 84 ± 0.8%; Cx3CR1: 80 ± 1.8%; Olig2: 60 ± 4.4%; mean ± SEM).

Pathway-specific coverage exceeded 75% for oxidative phosphorylation, metabolism, and mitochondrial central dogma machinery in neurons and astrocytes (**Fig. 1D**). The lower coverage in Olig2-Cre animals indicates that fewer MitoCarta proteins were recovered in this GFP-IC fraction.

### Cell-type-specific mitochondrial proteomes reveal distinct molecular specializations across brain cell types

To define the protein composition of cell-type-specific mitochondria in the mouse brain, we performed label-free semi-quantitative proteomics on immunocaptured mitochondria from four Cre-dependent MitoTag lines: Syn1-Cre (neurons), Cx3CR1-Cre (microglia), GFAP-Cre (astrocytes), and Olig2-Cre (oligodendrocytes). For each line, cell-type-specific mitochondria (GFP-IC) were compared with their corresponding whole-brain mitochondria reference (TOM22-IC), and relative protein enrichment was expressed as a log₂ fold change (log₂ FC = log₂[mean GFP-IC / mean TOM22-IC]). Proteins meeting replicate detection criteria and annotated in MitoCarta 3.0 were retained for subsequent analysis (Syn1: n = 672; Cx3CR1: n = 632; GFAP: n = 590; Olig2: n = 730). To define the protein composition of cell-type-specific mitochondria, we ranked all quantified MitoCarta 3.0 proteins in each MitoTag line by signed enrichment, expressed as log₂ fold change of cell-type-specific mitochondria (GFP-IC) relative to the whole-brain mitochondrial reference (TOM22-IC) (**Fig. 2A–D, Supplementary Table 2**). The four cell types showed markedly divergent enrichment profiles across the entire proteome. In microglia, most proteins ranked toward GFP-IC (85% positively enriched), indicating a broadly elevated mitochondrial proteome relative to the whole-brain reference. Neurons were more balanced, with 54% of proteins positively enriched and distinct subsets at both extremes. By contrast, most proteins in astrocytes (78%) and oligodendrocytes (80%) ranked toward the TOM22-IC reference, with only 22% and 20%, respectively, positively enriched. In oligodendrocytes this shift was broad and shallow, with few individual proteins reaching statistical significance.

**Fig. 2.**
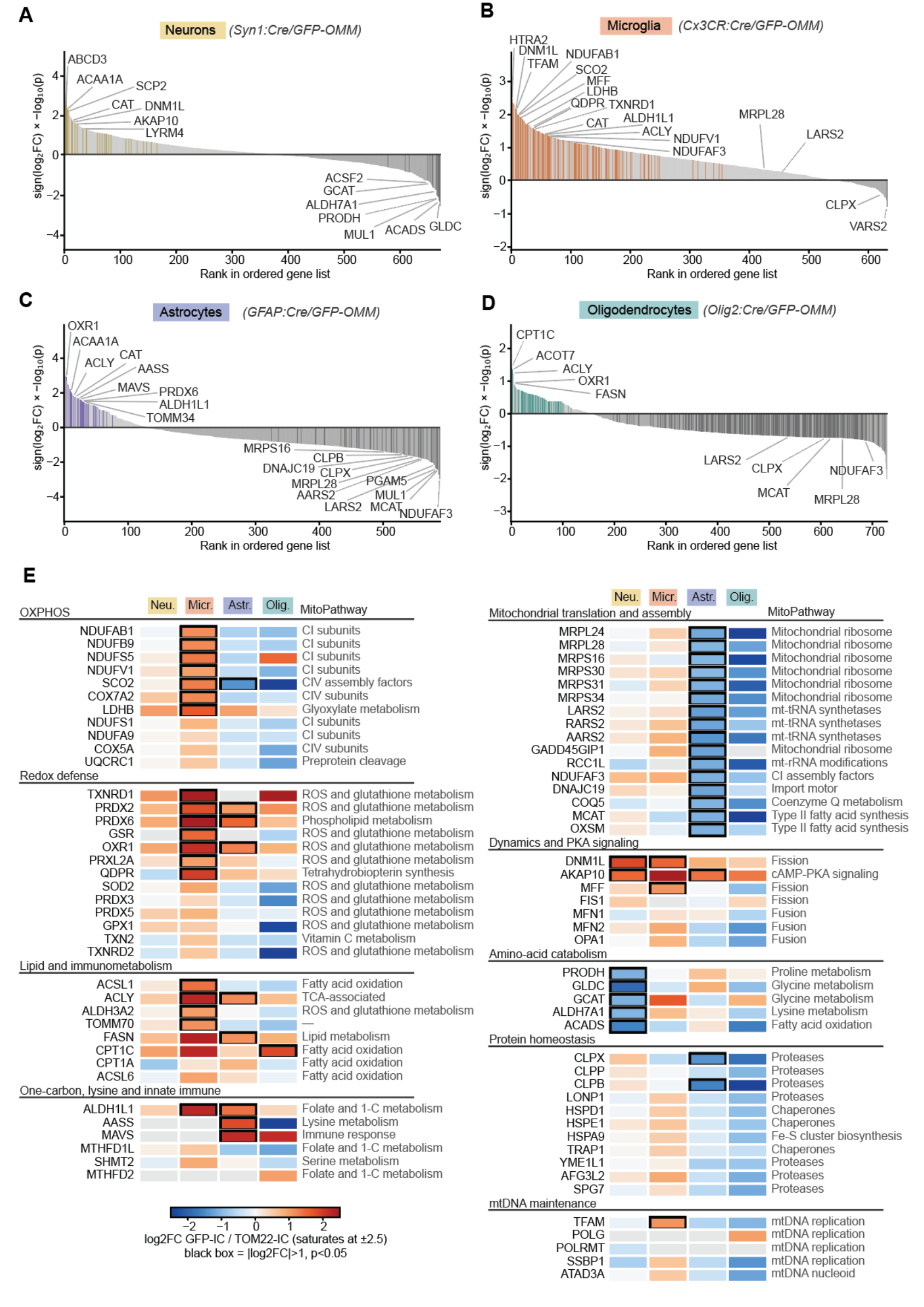
In vivo cell type specific mitochondrial proteomics reveal distinct molecular specializations across major brain cell types. (A–D) Rank-ordered protein enrichment for MitoCarta 3.0-annotated proteins identified in neurons (Syn1-Cre; A, n = 672), microglia (Cx3CR1-Cre; B, n = 632), astrocytes (GFAP-Cre; C, n = 590), and oligodendrocytes (Olig2-Cre; D, n = 729). Proteins were included if identified in ≥ 4 of 6 (Syn1-Cre, Cx3CR1-Cre), ≥ 5 of 7 (GFAP-Cre), or ≥ 2 of 3 (Olig2-Cre) replicates in either GFP-IC or TOM22-IC. Each bar is one protein, rank-ordered by the metric sign(log₂FC) × −log₁₀(p), where log₂FC = log₂(GFP-IC / TOM22-IC) and p is from a paired t-test across replicates. Positive values (left) indicate enrichment in cell-type-specific (GFP-IC) mitochondria; negative values (right) indicate enrichment in the whole-brain reference (TOM22-IC). Colored bars, proteins significantly enriched in GFP-IC (log₂FC > 1, p < 0.05; A, n = 10; B, n = 42; C, n = 21; D, n = 2); dark gray bars, proteins significantly enriched in TOM22-IC (log₂FC < −1, p < 0.05; A, n = 11; B, n = 0; C, n = 25; D, n = 0); light gray bars, not significant. Selected proteins are labeled. **(E)** Heatmap of selected differentially abundant mitochondrial proteins and functionally related proteins, organized by biological process and annotated with their corresponding MitoCarta 3.0 MitoPathways. Rows represent proteins and columns represent cell types (Syn1, Cx3CR1, GFAP, Olig2). Color indicates log₂ fold change (GFP-IC/TOM22-IC), with blue indicating relative depletion and red indicating relative enrichment in GFP-IC fractions. The color scale saturates at ±2.5. Black cell borders indicate proteins meeting the differential abundance criteria (|log₂FC| > 1 and p < 0.05) in the indicated cell type. Gray indicates missing or nonquantifiable values.

To identify the biological processes underlying these differences, we organized mitochondrial proteins according to MitoPathway annotations from MitoCarta 3.0 (**Fig. 2E**). This analysis revealed coordinated differences in respiratory chain composition, mitochondrial genome maintenance and expression, protein homeostasis, lipid metabolism, and redox regulation. Particularly striking was the relative preservation of mitochondrial gene expression machinery in neurons and microglia compared with its coordinated depletion in astrocytes and oligodendrocytes. Conversely, microglial mitochondria exhibited prominent enrichment of respiratory chain components and antioxidant defense proteins. Neuronal mitochondria were distinguished by the enrichment of mitochondrial fission regulators and peroxisome-associated lipid metabolic proteins. Together, these findings suggest that mitochondrial heterogeneity in the brain extends beyond differences in energy metabolism and encompasses fundamental aspects of mitochondrial maintenance, protein renewal, and interactions with other organelles.

### Neuronal mitochondria are enriched in fission machinery and depleted of glia-associated metabolic enzymes

Relative to the whole-brain mitochondrial reference (TOM22-IC), 10 proteins were enriched and 11 depleted in neuronal mitochondria (Syn1-Cre GFP-IC; |log₂FC| > 1, p < 0.05, paired t-test; **Fig. 2A**). The clearest enrichment was DRP1 (encoded by *Dnm1l*), the master regulator of mitochondrial fission (**Fig. 2A, E**). Neurons must distribute mitochondria across axonal and dendritic arbors that extend orders of magnitude further than any glial process, and fission is required for that distribution: conditional *Drp1* deletion in midbrain dopaminergic neurons depletes axonal mitochondria and causes neurodegeneration ^24^. Higher relative DRP1 abundance on neuronal mitochondria is consistent with that requirement. AKAP10 was also enriched, indicating machinery for localized PKA signaling on the neuronal outer membrane^25,26^. The depleted set offers an internal check on capture specificity. Among the 11 proteins more abundant in the whole-brain mitochondrial reference were GLDC, the catalytic component of the glycine cleavage system preferentially expressed in astrocytes ^27–29^ , and several additional metabolic enzymes, including PRODH, GCAT, ALDH7A1, and ACADS.

Five of the 10 neuronal GFP-IC-enriched proteins (ABCD3, ACAA1A, HSD17B4, CAT, and SCP2) are canonical peroxisomal proteins. All five are abundant peroxisomal constituents, and anti-GFP and anti-TOM22 capture need not recover organelle aggregates equally, so we interpret this as co-recovery of peroxisomal material rather than as a compositional property of neuronal mitochondria. Whether it reflects peroxisome-mitochondria membrane contacts, which support very-long-chain fatty acid catabolism and redox exchange ^30–32^, or non-specific carry-over cannot be resolved with the present data.

### Microglial mitochondria are enriched in OXPHOS, antioxidant defense, and immunometabolic proteins

Microglial mitochondria (Cx3CR1-Cre GFP-IC) exhibited significant enrichment of 41 proteins relative to the whole brain reference, with no significantly depleted proteins (**Fig. 2B**). Examination of the differentially abundant proteins revealed three prominent functional themes encompassing respiratory chain composition and mtDNA maintenance, antioxidant defense, and immunometabolic signaling. A striking feature of the microglial mitochondrial proteome was the coordinated enrichment of respiratory chain components, including four complex I subunits (NDUFAB1, NDUFB9, NDUFS5, and NDUFV1), the complex IV subunit COX7A2, and the complex IV assembly factor SCO2 (**Fig. 2E**) ^23,33,34^. This enrichment is particularly interesting given recent evidence that complex I-dependent reverse electron transport sustains microglial activation during chronic neuroinflammation ^11^. Microglial mitochondria were also enriched in TFAM, a key regulator of mtDNA packaging, copy number, and transcription ^35–38^. Notably, microglia-specific *Tfam* deletion alters microglial morphology and gene expression in a brain-region-dependent manner ^36^.

Complementing the enrichment of OXPHOS components, microglial mitochondrial fractions exhibited a pronounced enrichment of proteins involved in redox homeostasis, including TXNRD1, PRDX2, PRDX6, GSR, OXR1, and PRXL2A (FAM213A) ^39–43^. The coordinated enrichment of these proteins suggests an enhanced capacity for antioxidant defense and redox regulation. Enrichment of QDPR further links this molecular signature to tetrahydrobiopterin homeostasis and the regeneration of an essential cofactor for nitric oxide synthases ^44^.

A third distinguishing feature was the enrichment of proteins associated with immunometabolic regulation. These included ACSL1 and ACLY, which participate in inflammatory lipid remodeling and the metabolic regulation of histone acetylation in macrophages, alongside ALDH3A2, which mediates fatty aldehyde oxidation ^45–47^. Co-enrichment of LDHB, which catalyzes reversible interconversion of lactate and pyruvate ^48,49^, identifies a potential route for lactate utilization in microglia.

### Astrocyte mitochondria show enrichment of biosynthetic and innate immune proteins and depletion of mitochondrial translation proteins

Astrocytic mitochondria (GFAP-Cre) displayed a striking pattern, with 20 proteins significantly GFP-IC-enriched and 25 significantly depleted - the largest depletion cluster across all four cell types (**Fig. 2C**). Among the enriched proteins, several defined a lipid biosynthetic and one-carbon metabolic identity: FASN enrichment is consistent with the established role of astrocytic lipid synthesis in supporting synapse development and function ^50^. ACLY, also enriched in microglial GFP-IC, links TCA cycle activity to lipid synthesis by providing cytosolic acetyl-CoA (**Fig. 2E**) ^47^. ALDH1L1, a cytosolic folate metabolism enzyme and pan-astrocyte marker, was robustly enriched, supporting the astrocytic origin of the captured material ^4^. AASS enrichment is consistent with a role for lysine catabolism in astrocytes, where reducing its activity improves mitochondrial function in cellular models of pyridoxine-dependent epilepsy ^51^. MAVS enrichment is biologically coherent given that astrocytes can mount MAVS-dependent antiviral responses ^52^.

The 25 depleted proteins (**Fig. 2C, E**) formed one of the most internally consistent functional clusters in the dataset, comprising six mitoribosomal subunits (MRPL24, MRPL28, MRPS16, MRPS30, MRPS31, MRPS34), three mt-aminoacyl-tRNA synthetases (LARS2, RARS2, AARS2), the mitochondrial translation and membrane-insertion factor GADD45GIP1 (CRIF1), the mitoribosome assembly factor WBSCR16 (RCC1L), the complex I assembly factor NDUFAF3, the mitochondrial cochaperone DNAJC19, and the mitochondrial fatty acid synthesis enzymes MCAT and OXSM ^23,53–55^. This coherent depletion of mitochondrial translation and OXPHOS biogenesis proteins is consistent with cell-type differences in the abundance of selected OXPHOS components reported in the adult human neocortex and hippocampal formation ^56^.

### Oligodendrocyte mitochondria exhibit limited differential protein abundance but selective enrichment of lipid metabolism proteins

Oligodendrocyte mitochondria (Olig2-Cre) showed only 2 significantly enriched proteins and none were depleted (**Fig. 2D**). Among these, CPT1C - the brain-enriched isoform of carnitine palmitoyltransferase 1 - is a potentially novel finding. Unlike CPT1A and CPT1B, which support mitochondrial import of long-chain fatty acids for β-oxidation, CPT1C has been reported to localize predominantly to the endoplasmic reticulum in neurons ^57–59^. Its enrichment in the Olig2-Cre GFP-IC eluates is unexpected and may reflect an association with mitochondria or co-recovery of adjacent membranes; whether CPT1C contributes to the recently described capacity of oligodendroglia to mobilize myelin-derived fatty acids for axonal ATP production during energy deficit warrants direct investigation ^60^.

### MitoPathway-level analysis reveals systematic functional differences between cell-type-specific mitochondria

The heatmap of Fig. 2E integrates the four themes introduced above. Respiratory chain protein abundance showed the most dramatic divergence: microglia mitochondria were broadly enriched in OXPHOS components while astrocytes and oligodendrocytes showed systematically lower relative abundance. This provides evidence in mouse brain for cell-type differences in respiratory chain composition consistent with transcriptomic and biochemical data from human neocortex and from oligodendrocyte-specific respiratory chain mutants ^12,56,61^. Mitochondrial central dogma machinery showed a graded depletion from astrocytes (mean log₂ FC = −0.93) to oligodendrocytes (mean log₂ FC = −1.60), with neurons near zero and microglia trending positive (**Supplementary Table 2**). Because mitochondrial translation produces the 13 mtDNA-encoded OXPHOS subunits, the lower abundance of this machinery in glia may contribute to differences in respiratory complex biogenesis ^23^ ^60^. Lipid metabolism pathways bifurcated by cell-type function: oligodendrocyte enrichment centered on CPT1C, microglial enrichment on ACSL1, ACLY, and ALDH3A2, and astrocyte enrichment on FASN and ACLY, each reflecting the biosynthetic or inflammatory lipid program. Finally, the dynamics and signaling section of Fig. 2E showed similar patterns in neurons and microglia. Neuronal enrichment of DRP1 reflects the well-established requirement for fission in axonal mitochondrial distribution, while microglial enrichment of TOMM70 (which beyond facilitating protein import helps recruit the HSP90-associated TBK1-IRF3 machinery to the MAVS signaling complex upon viral RNA sensing) alongside astrocytic enrichment of MAVS itself, identifies OMM proteins that could contribute to cell-type-specific innate immune signaling ^24,52,62^.

### Cell types differ in the lifetimes of their mitochondrial proteins

We have previously reported that a subset of mitochondrial proteins in the mouse brain and heart persists for several months, in particular OXPHOS subunits retained at cristae ^17^. Because those measurements were made on bulk whole brain tissue, it is unknown whether this longevity is shared across brain cells or concentrated in lineages, such as postmitotic neurons or metabolically specialized glia. Protein turnover in neurons and glia has been compared in culture ^63^, and MitoTag has resolved the composition of cell-type-specific mitochondria in vivo ^6,9,21,22^, but to our knowledge, mitochondrial protein lifetimes have not been measured in vivo at cell-type resolution. To address this, we combined MitoTag mice with continuous ¹⁵N metabolic labeling. Mice carrying each Cre driver were fed ¹⁵N Spirulina chow for 4 months starting at 1 month of age as in our previous studies ^17^, GFP-tagged mitochondria were immunocaptured, and ¹⁴N (old) and ¹⁵N (new) peptides were quantified by LC-MS/MS (**Fig. 3A, Supplementary Table 3**) ^14,17,18^. Protein longevity was expressed as fractional abundance (FA; ¹⁴N/[¹⁴N + ¹⁵N]), where a higher FA indicates greater retention of the existing pre-label protein pool. We detected both ¹⁴N- and ¹⁵N-labeled peptides and obtained reliable FA values for 431, 402, 409, and 169 mitochondrial proteins in neurons, microglia, astrocytes, and oligodendrocytes, respectively. These data indicate that a fraction of each of these protein populations persists for at least four months despite ongoing protein synthesis and renewal. Using Euclidean clustering we resolved groups of proteins that were long lived in a single cell type (**Fig. S1A**; permutation P = 0.003), and found that FA was only modestly correlated between cell types (Spearman ρ = 0.26 to 0.46). Astrocytes had the shortest-lived mitochondrial proteome (median FA, 2.8% versus 3.7 to 3.9%; Wilcoxon signed-rank test, FDR < 10⁻⁶) (**Fig. 3B**). Notably FA did not relate to overall protein abundance (R² ≤ 0.067; **Fig. S1B**), indicating little linear association between FA and measured protein abundance. Within the OXPHOS system, subunits were modestly shorter lived than other mitochondrial proteins in three of four cell types (**P = 0.04 to 0.07; Fig. 3C**), and mtDNA-encoded subunits were the shortest lived, significantly so in neurons (**P = 0.019**). This pattern could reflect quality control of newly synthesized mitochondrial proteins, a process involving the m-AAA protease AFG3L2, while the LRPPRC–SLIRP complex supports mitochondrial translation and SLIRP protects LRPPRC from degradation ^55,64^.

**Fig. 3.**
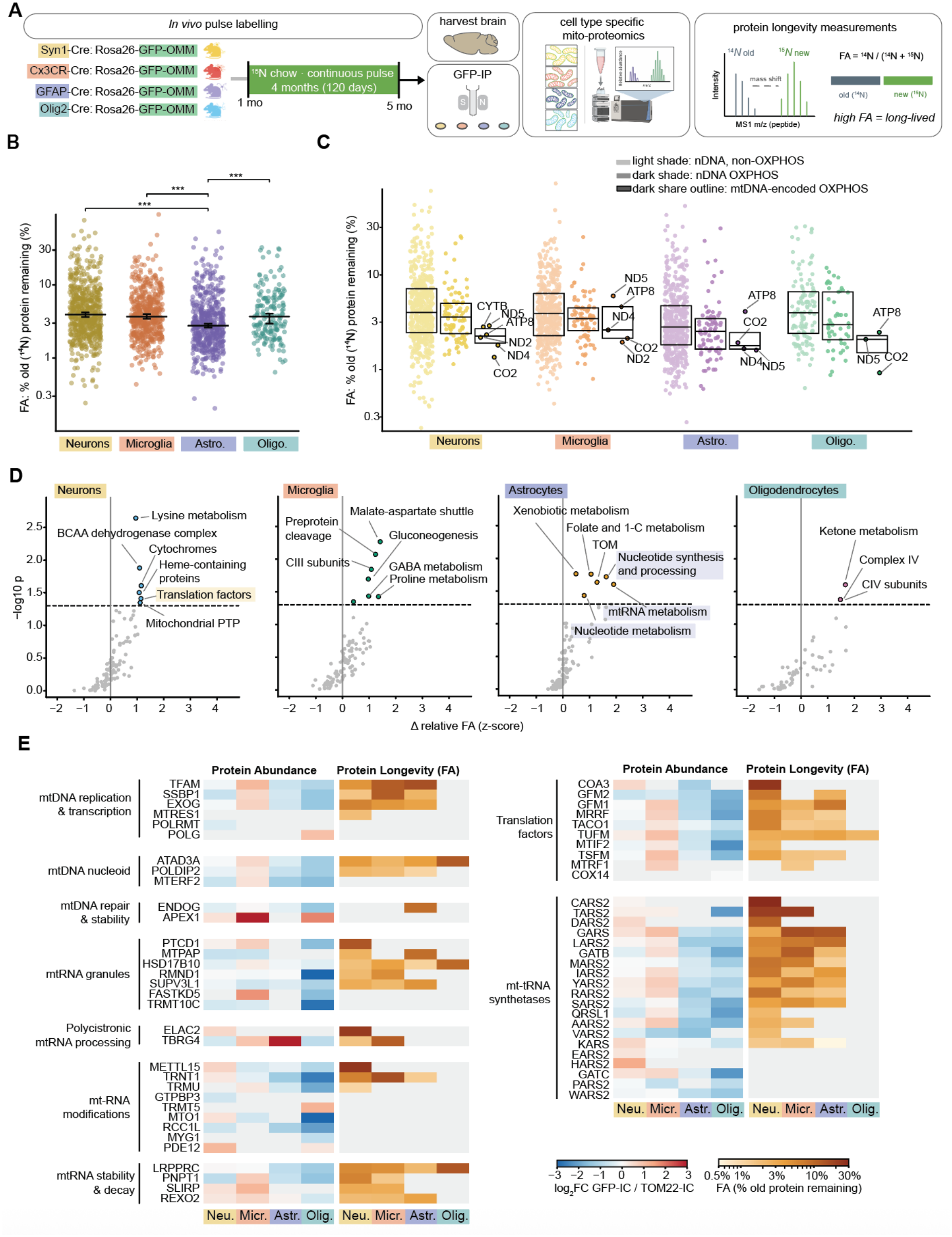
Cell-type-specific protein lifetimes in the mitochondrial proteome of the brain. **(A)** Experimental design. MitoTag mice (Rosa26-LSL-GFP-OMM) were crossed to Syn1-Cre (neurons), Cx3CR1-Cre (microglia), GFAP-Cre (astrocytes), or Olig2-Cre (oligodendrocytes) mice and fed ¹⁵N chow for 4 months (120 days) beginning at 1 month of age. Cell-type-specific mitochondria were isolated from brain homogenates by GFP immunocapture and analyzed by LC-MS/MS. FA = ¹⁴N/(¹⁴N + ¹⁵N) from MS1 intensities, the percentage of old protein remaining after the 4-month ¹⁵N pulse; any measurable FA indicates a long-lived protein, and higher FA indicates a longer-lived protein. **(B)** FA of mitochondrial proteins in each cell type. Each dot is one protein (genotype-mean FA, ≥ 2 animals); bars, median; error bars, 95% bootstrap confidence interval of the median (5,000 resamples). n = 431 (neurons), 401 (microglia), 409 (astrocytes), and 169 (oligodendrocytes) proteins. Kruskal–Wallis test across the four cell types, P = 3.6 × 10⁻¹³. **(C)** FA of nuclear-encoded non-OxPhos, nuclear-encoded OxPhos, and mtDNA-encoded OxPhos proteins; unfiltered genotype-mean FA, ≥ 2 animals per cell type; two-tailed Mann–Whitney U test, mtDNA-encoded versus nuclear-encoded OxPhos, P = 0.019, 0.73, 0.63, and 0.11 (neurons, microglia, astrocytes, oligodendrocytes). **(D)** Pathway-level differences in FA between cell types: volcano plots of MitoCarta 3.0 MitoPathways. x axis, difference in relative FA (median row z-score of FA across cell types, pathway members minus all other proteins); y axis, −log₁₀ P value (one-sided Mann–Whitney U test, uncorrected). Dashed line, P = 0.05. No pathway reached FDR < 0.10 (Benjamini–Hochberg). **(E)** Relative abundance and protein lifetime of the mtDNA maintenance and expression machinery. Rows are individual proteins grouped by MitoCarta 3.0 pathway: mtDNA replication and transcription, mtDNA nucleoid, mtDNA repair and stability, mtRNA granules, polycistronic mtRNA processing, mt-RNA modifications, mtRNA stability and decay, translation factors, and mt-tRNA synthetases. *Left,* relative abundance, log₂(GFP-IC / TOM22-IC) from spectral counts, clamped at ±3 (blue, TOM22-IC-enriched; red, GFP-IC-enriched). *Right,* FA (% old protein remaining) for the same proteins. Gray, not detected or no quantifiable FA in that cell type.

Analysis using the MitoPathways functional annotations identified mitochondrial pathways characterized by higher relative FA values in each cell type (**Fig. 3D**). In neurons, the long-lived proteins included lysine and branched-chain amino acid catabolic enzymes, cytochromes, and translation factors (P = 0.002 to 0.031). Respiratory chain subunits are known to turn over at heterogeneous rates within and between complexes ^65^, and the persistence of cytochromes in neurons is consistent with evidence that subsets of brain proteins are slowly renewed and that protein turnover differs between neurons and glia ^17,63,66^. In microglia, the malate-aspartate shuttle, gluconeogenesis, and complex III were enriched (P = 0.005 to 0.020), which suggests preferential retention of proteins involved in cytosolic-mitochondrial redox exchange and intermediary metabolism. Astrocytes showed higher FA for one-carbon, nucleotide, and mtRNA metabolism proteins, including CMPK2 and TFAM (P = 0.017 to 0.025, Supplementary Table 3); in oligodendrocytes, ketone body metabolism and complex IV were enriched (P = 0.025 and 0.042). Notably, the same MitoCarta categories were not enriched across cell types, paralleling previously described differences in the composition of brain mitochondria ^6^.

Given the persistence of proteins involved in mitochondrial gene expression, we next asked whether proteins responsible for mitochondrial genome maintenance were similarly long-lived. The nucleoid-associated proteins TFAM, SSBP1, and ATAD3A exhibited detectable persistent ¹⁴N-labeled pools, whereas the replication and transcription enzymes POLG and POLRMT and the nucleotide salvage kinases DGUOK and TK2 had no detectable residual ¹⁴N-labeled pools (**Fig. 3E, Supplementary Table 3**). A structural role for some of the former is plausible: TFAM is susceptible to LONP1-mediated degradation when it is not bound to DNA ^35,67^, so TFAM that is incorporated into nucleoids may be protected. Furthermore, ATAD3 has been implicated in nucleoid organization and inner-membrane architecture ^68,69^. CMPK2 is notable because it supplies nucleotides for new mtDNA synthesis in macrophages in response to inflammatory stimulation ^70^, and its persistence in astrocytes, together with TFAM, raises the possibility that astrocytes retain selected components of mtDNA packaging and nucleotide metabolism. Because mtDNA turns over independently of the cell cycle in postmitotic tissue, mitochondrial nucleotide salvage by DGUOK and TK2 contributes to its maintenance ^71,72^, and loss of mtDNA in astrocytes is sufficient to trigger reactive gliosis and spongiotic pathology ^13^. The absence of a detectable old pool for the effector and salvage proteins could reflect low abundance or rapid turnover, and we cannot distinguish between these possibilities with the present data. Nonetheless, the pattern suggests that selected proteins associated with nucleoids persist over the labeling interval, raising the question of whether their retention changes in settings associated with mtDNA deletions in aging neurons ^73^ or mtDNA release and cGAS–STING activation in aged microglia ^74^.

### Mitochondrial DNA is exceptionally stable in neurons, astrocytes, and oligodendrocytes

The long-term persistence of nucleoid proteins such as TFAM, SSBP1, and ATAD3A (Fig. 3E) raised the question of whether the mitochondrial genome they package is itself long lived. mtDNA replicates independently of the cell cycle and is thought to be continuously turned over in postmitotic cells ^71,72,75^, yet published *in vivo* estimates of mtDNA half-life span more than an order of magnitude, from about 9 days to almost a year, depending on tissue and method ^76–78^. Short-pulse radiolabeling studies estimated a mtDNA half-life of about 31 days in rat brain ^77^, and autoradiography suggested mitochondrial half-lives of 8–23 days across mouse brain cell types ^78^. By contrast, stable isotope approaches have yielded much longer estimates in heart and skeletal muscle ^76,79^, and stochastic models of mtDNA mutation accumulation are most consistent with half-lives on the order of months ^80^. To our knowledge, mtDNA turnover has not been measured *in vivo* at cell-type resolution in the brain.

To address this, we developed a nucleoside-level isotope-tracing strategy. Cell-type-specific mitochondria were immunocaptured from MitoTag mice labeled with ¹⁵N-Spirulina chow for 4 months. Intact mtDNA was extracted and enzymatically hydrolyzed to 2′-deoxyribonucleosides for high-resolution LC-MS analysis (**Fig. 4A, Supplementary Table 4**). PCR of two mtDNA encoded genes (*mt-Rnr2* and *mt-Nd1*) produced strong products, whereas two nuclear DNA encoded genes (*B2m* and Hk2) produced none, confirmed that the purified DNA was mitochondrial and free of detectable nuclear DNA (**Fig. S2A**). Because each deoxyribonucleoside retains all nitrogen atoms of its nucleobase, a molecule synthesized entirely from ¹⁴N or ¹⁵N precursors is resolved as a discrete isotopologue peak: for deoxyadenosine (dA), [M+H]⁺ is predicted at m/z 252.1091 when all five nitrogens are ¹⁴N (measured, 252.1102, **Fig. 4B red**) and at 257.0943 when all five are ¹⁵N (measured, 257.0952; **Fig. 4B green**). Unlabeled dA, deoxycytidine (dC), and deoxyguanosine (dG) standards eluted as single peaks at the predicted masses (**Fig. S2B**). Deoxythymidine (dT), the fourth DNA nucleoside, could not be measured reliably was excluded from all analyses (see Methods and Limitations); the labeling fractions reported here are therefore based on dA, dC, and dG. Importantly, these nucleosides were released from purified, intact mtDNA, so they report on the age of the genome itself rather than on free nucleoside or dNTP pools, which are the usual target of nucleoside measurements ^81,82^. A similar strategy, using ²H₂O labeling of deoxyribose, has been used to measure mtDNA synthesis in rat muscle and heart ^79^.

**Fig. 4.**
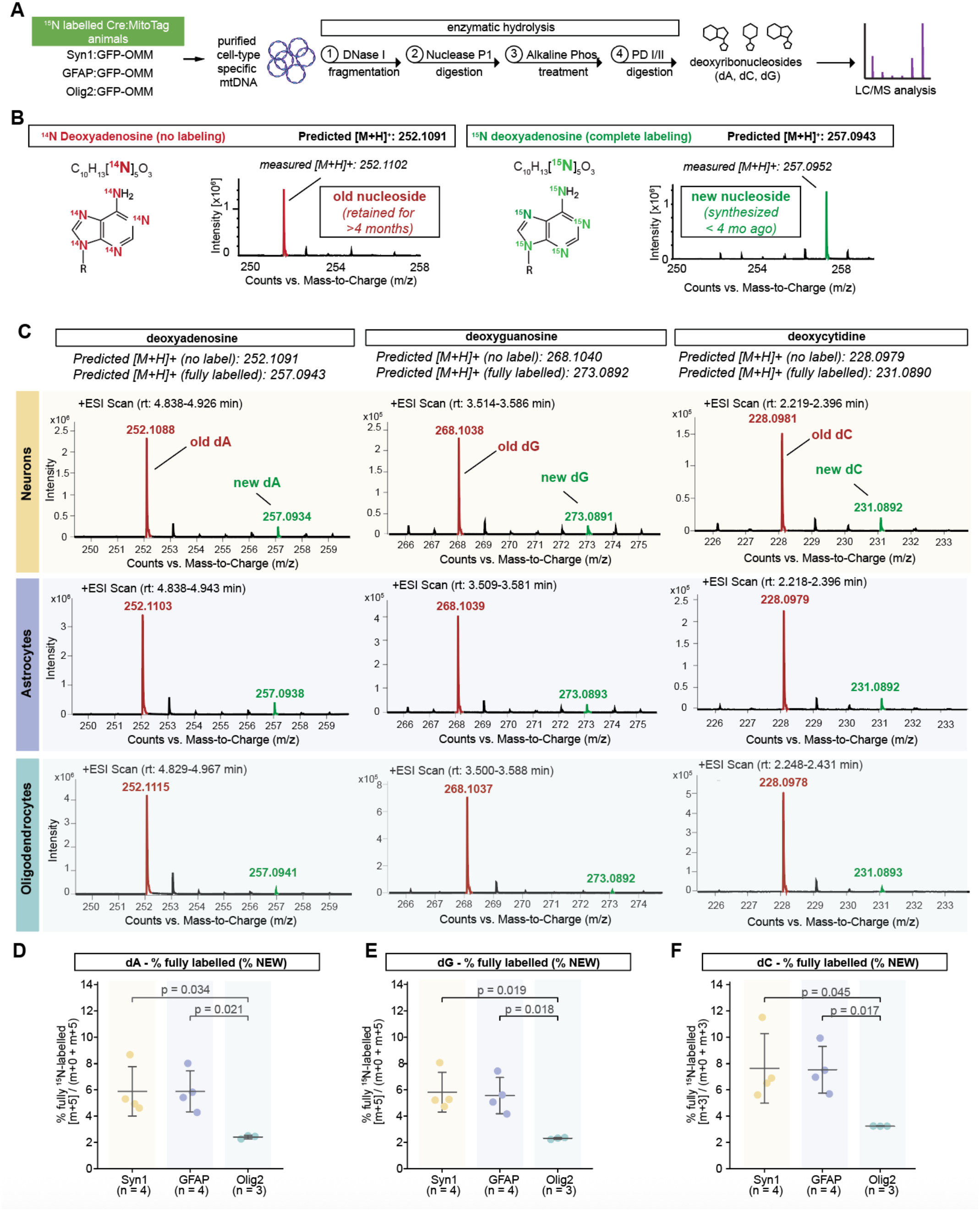
Mitochondrial DNA is long lived in neurons, astrocytes, and oligodendrocytes. **(A)** Experimental design. Cell-type-specific mitochondria were immunocaptured; intact mtDNA was purified, enzymatically hydrolyzed to 2′-deoxyribonucleosides, and analyzed by RP-LC–ESI-QTOF MS. **(B)** Structure of deoxyadenosine (dA) with its five nitrogen atoms highlighted (¹⁴N, dark red), predicted [M+H]⁺ values, and representative +ESI scans of dA released from unlabeled (¹⁴N; predicted m/z 252.1091, measured 252.1102) and fully labeled (¹⁵N; predicted m/z 257.0943, measured 257.0952) mouse brain mtDNA. **(C)** Representative +ESI scans of dA, dG, and dC (columns) from mtDNA of neurons, astrocytes, and oligodendrocytes (rows). ¹⁴N peaks correspond to old nucleosides synthesized before labeling; fully ¹⁵N peaks correspond to nucleosides synthesized during labeling (new). **(D-F)** Percentage of each nucleoside that was fully ¹⁵N-labeled (new) or fully ¹⁴N-labeled (old), calculated as full/(m+0 + full); partially labeled isotopologues were excluded. Points, individual samples; bars, mean ± SD. n = 4 (Syn1-Cre), 4 (GFAP-Cre), and 3 (Olig2-Cre) samples.

Across three cell types (neurons, astrocytes and oligogendrocytes) and three nucleosides (dA, dG and dC), the ¹⁴N (old) isotopologue dominated (**Fig. 4C – red peaks**). After 4 months of ¹⁵N labeling, only 5.6– 7.6% of each nucleoside in neuronal and astrocytic mtDNA was fully ¹⁵N-labeled, and 92.4–94.4% remained fully ¹⁴N-labeled (**Fig. 4D-F**). Oligodendrocyte mtDNA was the most stable: 2.3–3.2% of each nucleoside was fully labeled and 96.8–97.7% was unlabeled, significantly less new synthesis than in astrocytes (dA, P = 0.021; dC, P = 0.017; dG, P = 0.018) or neurons (dA, P = 0.034; dC, P = 0.045; dG, P = 0.019; Welch’s t test). Neurons and astrocytes did not differ (P > 0.8). The three nucleosides agreed closely within each sample, as expected if they report the same population of mtDNA molecules. Because we counted only fully labeled and fully unlabeled molecules these values are conservative estimates of new synthesis.

These measurements indicate that most mtDNA present before labeling began was retained, unreplaced, for 4 months in every major brain cell type examined, and that oligodendrocytes replace their mitochondrial genome most slowly. This ranking parallels the low mitochondrial content and motility of mature oligodendrocytes ^83,84^, the capacity of myelinating oligodendrocytes to sustain myelin and axonal integrity without respiration ^12^, and the depletion of mitochondrial central dogma machinery from oligodendrocyte mitochondria (**Fig. 2E**). It also extends the longevity of nucleoid proteins (**Fig. 3E**) to the DNA they package, suggesting that the nucleoid as a whole is a long-lived structure.

### Brain mtDNA persists for months to years, whereas liver mtDNA is rapidly replaced

The limited new mtDNA synthesis over 4 months in all three brain cell types (**Fig. 4**), suggested that the brain mitochondrial genome may persist far longer than the labeling window. To measure mtDNA lifetime directly over a longer interval, we generated an independent mouse cohort using a two-generation labeling scheme (**Fig. 5A, Supplementary Table 4**)^15,18,85^. Female mice were fed ¹⁵N chow for 3 months, bred, and maintained on ¹⁵N chow through gestation and nursing, so that offspring were fully ¹⁵N-labeled (“born heavy”). These pups were switched to standard ¹⁴N chow at weaning (postnatal day 28) and sacrificed after 0, 2, 4, 6, or 10 months of chase. In this design the signal is reversed: the fully ¹⁵N isotopologue reports mtDNA synthesized before the chase (old), and the fully ¹⁴N isotopologue reports mtDNA synthesized afterward (**Fig. 5B**). We isolated mitochondria from whole brain and liver, which served as a control tissue with more rapid cellular and mitochondrial renewal, and analyzed mtDNA nucleosides as above. At the start of the chase, essentially all dA, dC, and dG in both tissues was fully ¹⁵N-labeled (≥ 99.7% of fully labeled plus unlabeled signal), confirming complete labeling of the mtDNA pool (**Fig 5B, top traces**).

**Fig. 5.**
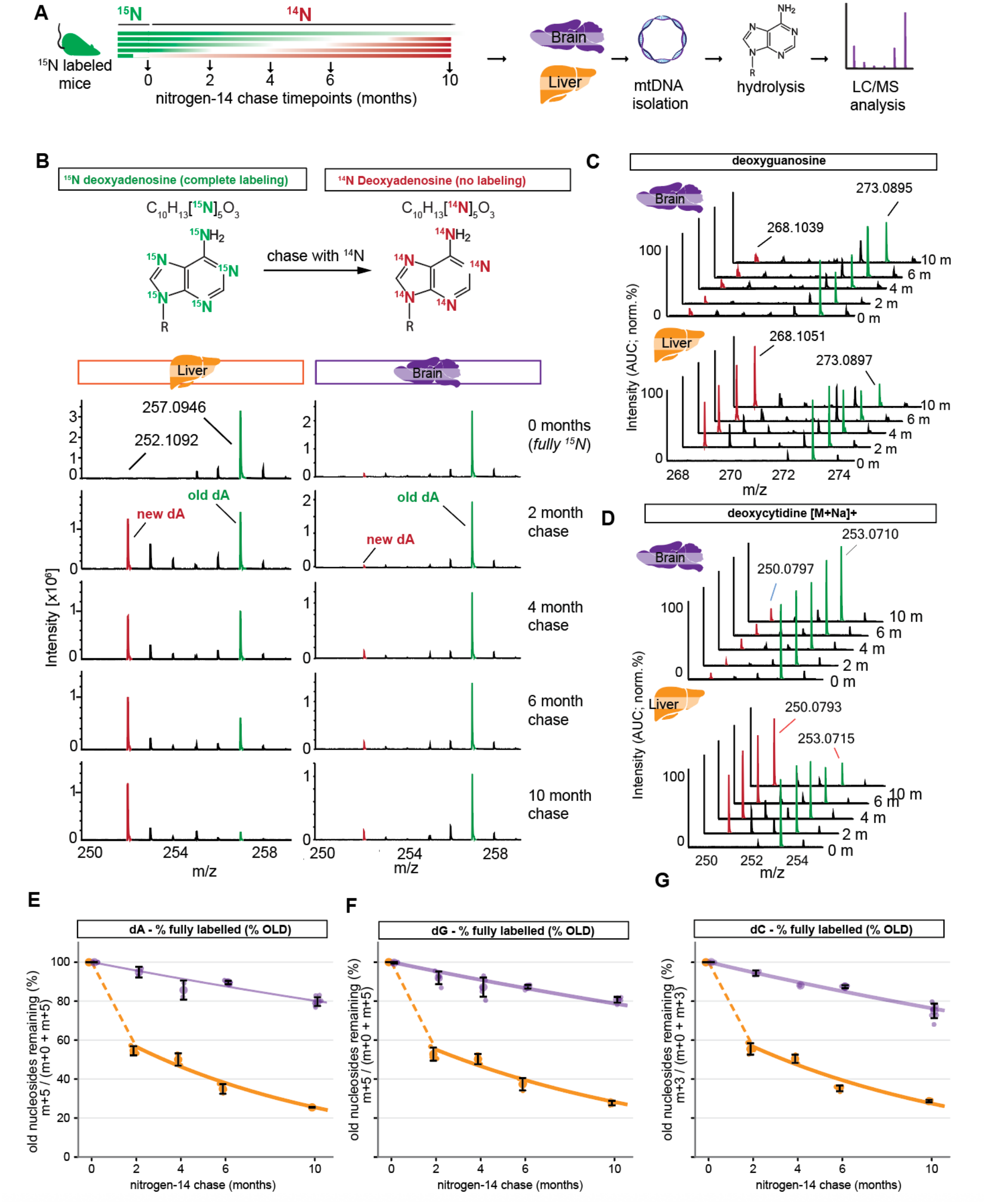
Brain mtDNA persists for months, whereas liver mtDNA is rapidly replaced. **(A**) “Born heavy” puls-chase design. Females were fed ¹⁵N chow for 3 months, bred, and kept on ¹⁵N chow through gestation and nursing; fully labeled offspring were switched to ¹⁴N chow at weaning (postnatal day 28) and sacrificed after 0, 2, 4, 6, or 10 months of chase. Mitochondria were isolated from whole brain and whole liver by TOM22 immunocapture, and mtDNA was purified, hydrolyzed, and analyzed as in Fig. 4. **(B)** Structure of dA as it transitions from fully ¹⁵N-labeled (old; nitrogens in green) to fully ¹⁴N (new; nitrogens in dark red), with representative +ESI scans of dA from liver and brain mtDNA across the chase. **(C and D)** Representative +ESI scans of dG (C) and dC (D) across the chase; dC is shown as the [M+Na]⁺ ion. **(E to G)** Percentage of the original ¹⁵N-labeled dA (E), dG (F), and dC (G) remaining, calculated as full/(m+0 + full). Small points, individual injections; large points, mean ± SD. Brain, single-exponential fit; liver, two-phase fit, with the 0–2-month segment dashed because it is not resolved by the sampling.

The two tissues diverged sharply during the chase (**Fig. 5B to D**). In liver, the ¹⁴N (new) dA peak was already prominent after 2 months and grew steadily thereafter, so that only 54.5% of the original ¹⁵N dA remained at 2 months, 50.0% at 4 months, 34.9% at 6 months, and 25.5% at 10 months (**Fig. 5B,E**). dG and dC followed the same trajectory (28.6% and 27.7% remaining at 10 months; Fig. 5C and F, D and G, respectively). Liver loss was biphasic: about 43–45% of the original mtDNA was replaced within the first 2 months, a phase our sampling could not resolve, and the remainder was replaced with a half-life of about 7–8 months. In brain, by contrast, the ¹⁵N (old) peak dominated at every time point. After 10 months, 79.8% of dA, 75.0% of dG, and 80.7% of dC in brain mtDNA was still fully ¹⁵N-labeled, meaning that only about 20–25% of the brain mitochondrial genome had been replaced (**Fig. 5E to G**). Brain retention fit a single exponential with a half-life of about 26–31 months across the three nucleosides, a time scale approaching the lifespan of a laboratory mouse.

These results establish that mtDNA in the adult mouse brain is among the most long-lasting molecules in the cell. The brain half-life we measure is more than 20-fold longer than the 31 days estimated by short-pulse radiolabeling in rat brain ^77^, consistent with the longer half-lives obtained with stable isotopes in other postmitotic tissues ^76,79^. Short radioactive pulses preferentially label recently replicated molecules and may therefore outweigh a rapidly cycling subpopulation, whereas the born-heavy design labels the entire pool and follows its bulk fate. In liver, the early phase replaced nearly half of the mtDNA within 2 months, faster than mouse hepatocytes are themselves renewed, which takes hundreds of days ^86,87^. Because the chase began at weaning, this phase is likely to combine mtDNA turnover within existing hepatocytes with new mtDNA made as the liver grows to adult size. Because the whole-brain measurement combines all cell types, and oligodendrocyte mtDNA was the most stable in Fig. 4, the brain half-life likely varies by lineage around this bulk value.

## DISCUSSION

Our data provides a cell-type-resolved proteomic atlas of brain mitochondria and demonstrates that the mitochondrial genome in the adult brain is extraordinarily long-lived, with a half-life approaching two years. The combined picture of divergent mitochondrial proteomes across the four major cell lineages, matched by profound differences in mtDNA turnover, establishes that cell identity is encoded not only in the nuclear transcriptome but in the molecular composition and temporal dynamics of the organelle itself.

### Cell-type-specific mitochondrial proteomes reflect the metabolic and immune identities of their host cells

The most striking proteome divergences were found in microglia and oligodendrocytes. Microglial mitochondria harbor elevated OXPHOS components, antioxidant enzymes, and lipid-inflammatory signaling proteins relative to the whole-brain average. This is consistent with microglia maintaining mitochondria in a constitutively primed state to support rapid transitions between homeostatic and activated states ^36,88^. The coordinated enrichment of Complex I subunits, TFAM, LDHB, TXNRD1, PRDX2, PRDX6, ACSL1, and ACLY in microglial mitochondria suggests that oxidative capacity and antioxidant defense are co-regulated in these cells. A configuration that allows microglia to generate reactive oxygen species for pathogen killing while protecting their own mitochondria from collateral damage. The parallel enrichment of TOMM70, which at the OMM bridges protein import and MAVS-TBK1-IRF3 innate immune signaling ^62^, places the mitochondrial surface directly at the intersection of proteome maintenance and antiviral defense in microglia.

Oligodendrocyte mitochondria presented a different form of specialization. A broad depletion of the mitochondrial translation and OXPHOS assembly machinery. The depletion of mitoribosomes, mt-tRNA synthetases, and OXPHOS assembly factors in oligodendrocyte mitochondria provides direct proteomic evidence for the transcriptomics-based model that mature myelinating oligodendrocytes rely less on oxidative phosphorylation than neurons. Consistent with their documented tolerance of respiratory chain deficiency under baseline conditions ^12,84,89^. The enrichment of CPT1C (the brain-specific carnitine palmitoyltransferase isoform) as the top oligodendrocyte-enriched mitochondrial protein is intriguing in light of recent evidence that oligodendroglia mobilize myelin-derived fatty acids through β-oxidation to fuel axonal ATP production during energy deficit ^60^; whether CPT1C contributes to this pathway in myelinating cells warrants direct future investigation. Astrocyte mitochondria, by contrast, were enriched for lipid biosynthetic enzymes (FASN, ACLY) and the pan-astrocyte marker ALDH1L1 ^4,50^. Alongside a relative depletion of the same translational machinery that was absent from oligodendrocytes. A pattern that validates the astrocyte-to-neuron energy supply model in which astrocytes prioritize biosynthetic rather than oxidative metabolism ^50,56^.

### mtDNA in the adult brain is among the most long-lasting macromolecules in postmitotic cells

Our isotope-tracing experiments revealed that after four months of ¹⁵N labeling from one to five months of age, only 2.3-7.6 % of mtDNA nucleosides in neurons, astrocytes, and oligodendrocytes were newly synthesized. Oligodendrocytes replace their mitochondrial genome most slowly. The born-heavy chase experiment extended this finding to a ten-month interval and yielded a brain mtDNA half-life of approximately 26-31 months, a timescale approaching the laboratory mouse lifespan. This estimate is roughly twenty-fold longer than the 31-day half-life inferred from short-pulse radiolabeling in rat brain ^77^, and is more consistent with multi-month estimates obtained with stable isotopes in cardiac and skeletal muscle ^76,79^ and with stochastic models of mtDNA mutation accumulation in aging brain ^80^. The discrepancy with earlier radiolabeling studies likely reflects a methodological difference: short radioactive pulses preferentially label a rapidly cycling subpopulation of mtDNA molecules and thereby underestimate the half-life of the full mtDNA pool. Our born-heavy design labels the entire pool by birth and though the first month of life, and follows its decay over physiologically relevant timescales. Together with the finding that the nucleoid proteins TFAM, SSBP1, and ATAD3A persist in neuronal mitochondria for at least four months (Fig. 3 D,E), these results suggest that entire nucleoids (i.e., DNA and proteins) are maintained together as long-lived structures in the brain, undergoing little net replacement under normal conditions.

### Slow mtDNA turnover has implications for mutation accumulation and genome integrity over a lifetime

A consequence of infrequent replication is that the mitochondrial genome is potentially vulnerable to physical damage including oxidative lesions such as 8-oxo-deoxyguanosine, which increases with age in human brain mtDNA ^90^ - for extended periods on the same DNA molecules. The clonal expansion of large-scale deletions through relaxed replication, a proposed mechanism for age-dependent heteroplasmy shifts ^75^, would likewise proceed slowly in the brain, consistent with deletions reaching significant levels only in aged human substantia nigra neurons ^73,91^. The persistence of approximately 80% of brain mtDNA for at least ten months also implies that POLG-mediated linear degradation and basal mitophagy remove only a small fraction of intact genomes in steady state ^92–94^. Perhaps operating selectively on damaged molecules or mtDNA-free organelles. This interpretation is supported by the recent observation that most axonal mitochondria in cortical pyramidal neurons lack mtDNA altogether ^22,95,96^, suggesting that selective quality control rather than bulk turnover maintains mtDNA integrity in the brain.

### Oligodendrocytes show the most extreme mtDNA longevity, mirroring their proteome

The ranking of mtDNA turnover rates (oligodendrocytes < neurons ∼ astrocytes) mirrors the oligodendrocyte-specific depletion of mitochondrial replication and translation machinery in the proteome (Fig. 2E) and the low mitochondrial content and motility of mature myelinating cells ^83,84^. The relatively low OXPHOS capacity and limited mtDNA renewal in oligodendrocytes suggest that their mitochondria are characterized by low metabolic activity and exceptional genome persistence. Long-lived mtDNA in oligodendrocytes raises the possibility that the mitochondrial genome in white matter is particularly susceptible to age-associated damage accumulation, a hypothesis now testable in the future using the cell-type-specific isotope-tracing platform described here.

### Limitations

The whole-brain born-heavy chase measurement (Fig. 5) integrates across all brain cell types, so the bulk half-life of 26–31 months is a composite average that spans a range of cell-type-specific values centered on the oligodendrocyte-to-neuron axis defined in Fig. 4. The continuous labeling experiment (Fig. 4) and the born-heavy chase (Fig. 5) used different labeling designs and somewhat different age ranges, limiting direct comparison of absolute synthesis rates. Our quantification scheme only considered the fully labeled and fully unlabeled isotopologues and excluded the partially labeled molecules. These likely arose from isotope dilution of the precursor pools. particularly in liver at early chase time points (reaching ∼19% of signal at 2 months), making estimates of new synthesis conservative. In addition, our LC-MS workflow did not yield consistent detection or quantification of deoxythymidine (dT), which was the weakest analyte across experiments, so dT was excluded and all isotopologue measurements rely on dA, dC, and dG. Because the three remaining nucleosides gave concordant labeling fractions (Fig. 4C, D), we do not expect this to change our conclusions, but an independent dT measurement would provide an additional internal check on the labeled fraction and would require further method development, such as optimized ionization conditions, chromatographic retention or a more sensitive instrument configuration. Finally, the proteomic comparisons are relative rather than absolute. Thus the enrichment and depletion are expressed as fold change versus the whole-brain TOM22-IC reference, so the abundance of proteins present equally in all cell types is not revealed by this design.

### Outlook

The cell-type-specific mitochondrial proteome atlas and the mtDNA longevity measurements reported here define the molecular and temporal baseline of brain mitochondrial biology across four major brain cell lineages. Our protein-level data from intact mouse brain reveal distinct mitochondrial profiles in microglia and oligodendrocytes. These differences may explain why mitochondrial dysfunction promotes neuroinflammation in microglia but white matter degeneration in oligodendrocytes. Brain mtDNA has a half-life approaching the lifespan of the animal. This exceptional persistence has implications for somatic mutation accumulation, nucleoid dynamics, and mitochondrial quality control in postmitotic cells. It also suggests that maintaining genome fidelity in the brain presents distinct challenges compared with rapidly renewing tissues.

## METHODS

### Ethics statement

All animal care and experiment protocols in this study were conducted under the guidelines set by the National Institutes of Health Guide for the Care and Use of Laboratory Animals handbook. The protocols were reviewed and approved by the Animal Care and Use Committee of Northwestern University (protocols IS00004793 and IS00010858).

### Animals

All procedures were approved by the Northwestern University IACUC. MitoTag mice (Rosa26-LSL-GFP-OMM; JAX #032675^6^ were crossed to Syn1-Cre (JAX #003966), GFAP-Cre (JAX #012886), Cx3CR1-Cre (JAX #025524), and Olig2-Cre (JAX #011001).

### Stable ^15^N isotope labeling of mammals

^15^N isotope labeling was accomplished essentially as previously described ^15,17,18^. For the metabolic pulse-labeling experiments (Figs. 3 and 4), mice (Blk6J) were switched from standard chow to ¹⁵N-enriched chow (CIL) at 1 month of age and maintained on the labeled diet for 4 months, until tissue collection at 5 months of age. For the two-generation mtDNA chase experiment (Fig. 5), dams (CD1) were fed ¹⁵N-enriched chow for 3 months before breeding and throughout gestation and nursing. Offspring were switched to standard ¹⁴N chow at weaning (postnatal day 28), and tissues were collected after 0, 2, 4, 6, or 10 months of chase. Both sexes were included in all experiments; whole brain and liver were collected for mitochondrial isolation.

### Mitochondria isolation

Mitochondria were isolated with the Mitochondria Extraction Kit - Tissue (Miltenyi Biotec, 130-097-340) and the Mitochondria Isolation Kit (Miltenyi Biotec, 130-096-946) according to the manufacturer’s instructions. Solution 2, Solution 3, Protease Inhibitor Buffer, Extraction Buffer, and 1× Separation Buffer were prepared fresh and kept ice-cold, and all centrifugations were at 4 °C. Tissue (50– 100 mg) was rinsed twice in Solution 2, minced in 0.5 ml of Extraction Buffer, incubated on ice for 30 min, and pelleted (300 × g, 5 min). The pellet was resuspended in 2 ml of Protease Inhibitor Buffer and dissociated in a gentleMACS C Tube (program m_mito_tissue_01). The homogenate was briefly centrifuged (200 × g, 30 s), passed through a 70-µm Pre-Separation Filter with two 1-ml Solution 3 washes, and cleared at 500 × g for 5 min. The supernatant was brought to 10 ml with Separation Buffer and incubated with 50 µl of anti-TOM22 MicroBeads (whole tissue) or anti-GFP MicroBeads (MitoTag; cell-type-specific) for 1 h at 4 °C with gentle rotation. Samples were applied through a 30-µm Pre-Separation Filter to an equilibrated LS Column on a MACS Separator, washed three times with 3 ml of Separation Buffer, and eluted off the magnet in 1.5 ml of Separation Buffer with the plunger. Mitochondria were pelleted (9,000 × g, 2 min) and stored at −80 °C.

### mtDNA purification and purity

mtDNA was purified with the Puregene Tissue Core Kit (Qiagen). Each mitochondrial pellet (from 100mg of tissue) was lysed in 300 µl of Cell Lysis Solution (65 °C, 15 min), digested with 1.5 µl of Proteinase K (55°C, overnight), and treated with 1.5 µl of RNase A Solution (37 °C, 60 min). Protein was precipitated with 100 µl of Protein Precipitation Solution (vortex 20 s; 14,000 × g, 3 min), and DNA was precipitated from the supernatant with 300 µl of isopropanol and 0.5 µl of Glycogen Solution (50 inversions; 14,000 × g, 1 min), washed with 300 µl of 70% ethanol, air-dried for 5 min, and dissolved in 87 µl of HPLC-grade water. DNA concentration was measured on a NanoVue spectrophotometer (GE Healthcare). Absence of nuclear DNA was confirmed by end-point PCR with primers against mitochondrial mt-Rnr2 (16S rRNA; 125 bp) and mt-Nd1 (86 bp) and nuclear B2m (83 bp) and Hk2 (116 bp) (fig. S2A; primer sequences in fig. S2A).

### Hydrolysis to deoxyribonucleosides

To each 87-µl mtDNA sample, 10 µl of 100 mM MgCl₂, 1 µl of 1 M Tris-HCl (pH 7.4), and 4 µl of DNase I (10 U/µl) were added (37 °C, 30 min). After addition of 1 µl of 3 M sodium acetate (pH 5.2) and 1 µl of nuclease P1 (1 U/µl), samples were incubated for 1 h at room temperature. Then 10 µl of 1 M Tris-HCl (pH 8.0) and 1 µl of alkaline phosphatase (1 U/µl) were added (1 h, room temperature), followed by 1 µl each of phosphodiesterase I and phosphodiesterase II (0.01 U/µl; 30 min, room temperature). Because alkaline phosphatase removes the 5′-phosphate from the released mononucleotides, the final products are 2′-deoxyribonucleosides. Samples were dried in a SpeedVac and stored at −80 °C.

### LC-MS

Deoxyribonucleosides were analyzed by reversed-phase liquid chromatography (RP-LC) coupled to electrospray ionization (ESI) high-resolution accurate-mass (HRAM) MS. Separation used an Agilent 1290 Infinity II UHPLC (binary pump, autosampler at 4.0 °C, multicolumn compartment) with an Agilent Poroshell 120 SB-AQ column (1.9 µm, 2.1 × 100 mm) at 40.0 °C. Mobile phase A was Milli-Q water with 0.5 mM ammonium fluoride, and mobile phase B was LC-MS-grade methanol (Fisher). The gradient was 100% A for 0–1.0 min, linear to 15% B by 2.0 min, linear to 99% B by 8.0 min, held for 2.0 min, and returned to starting conditions for 2.0 min (total, 12.0 min) at 0.300 ml/min with a 20.0-µl injection. A multiwash needle protocol with three wash solvents and seat backflush minimized carryover. Detection was on an Agilent 6545 Q-TOF with a dual Agilent Jet Stream ESI source in positive-ion mode, acquiring full-scan MS from m/z 10 to 1000 at 3 spectra/s. Source settings were: gas temperature, 300 °C; drying gas, 12 l/min; sheath gas temperature, 300 °C; sheath gas, 11 l/min; nebulizer, 45 psi; capillary, 3500 V; fragmentor, 105 V; skimmer, 65 V; octopole RF, 750 V. Reference masses purine (10 µM; m/z 121.0509) and hexakis(1H,1H,3H-tetrafluoropropoxy)phosphazine (2.0 µM; m/z 922.0098), in 5% Milli-Q water in LC-MS-grade acetonitrile, were delivered continuously to the reference nebulizer (15 µl/min) by an Agilent 1260 Infinity II isocratic pump (1.500 ml/min, 1:100 split) for real-time mass correction. Acquisition was controlled by MassHunter Acquisition (v10.0). Unlabeled dA, dC, and dG standards (Sigma; 0.125 nM) were run to confirm retention times and masses (fig. S2B).

### Isotopologue quantification

Isotopologue abundances were extracted in Agilent MassHunter (Profinder) using the elemental formula of each nucleoside, a 5-ppm m/z tolerance, a ±0.2-min retention-time window, and EIC core-area integration, and were corrected for natural isotope abundance. dA and dG were quantified as [M+H]⁺; dC was quantified as [M+H]⁺ (m/z 228.0979 and 231.0890); representative dC spectra in Fig. 5D show the [M+Na]⁺ ion (predicted m/z 250.0798 and 253.0709). For each nucleoside, the fully unlabeled (m+0) and fully labeled isotopologues (dA and dG, m+5; dC, m+3) were used, and the fraction fully labeled was calculated as full/(m+0 + full). Deoxythymidine (dT) was excluded because it could not be detected or quantified consistently across samples. Partially labeled isotopologues, which arise from incorporation of partially labeled precursors, were excluded. In the pulse experiment (Fig. 4), the fully ¹⁵N fraction represents new mtDNA; in the chase experiment (Fig. 5), it represents mtDNA remaining from before the chase. <u>Statistics and fitting.</u> Group differences in Fig. 4 were tested with two-sided Welch’s t tests (n = 4, 4, and 3 samples). For Fig. 5, brain retention was fit to single-exponential model (*R*(*t*) = 100e^−*k*t^) and liver retention to biexponential model (*R*(*t*) = *A*e^−*k*₁t^ + (100-*A*)e^−*k*₂t^ ) by nonlinear least squares using SciPy; half-lives were calculated as ln(2)/*k*.

### MS proteomics sample preparation: Immuno-isolated mitochondria

Immuno-isolated mitochondria were resuspended in 20 mM Tris-HCl, pH 8.0, incubated with 4 mM DTT at 56°C for 30 min, and alkylated with 10 mM IAA for 20 min in the dark. Samples were digested with sequencing-grade modified trypsin overnight at 37°C with shaking, spun down (15,000 *g* for 15 min at RT), placed in a new tube, and acidified with TFA to a final concentration of 0.1%. 100 µg of digested and acidified sample was fractionated using a High pH Reversed-Phase Peptide Fractionation Kit (84868; Pierce). Fractions were step eluted in 300 µl buffer of increasing acetonitrile (ACN) concentrations with decreasing concentrations of triethylamine (0.1%) per the manufacturer. Samples were dried down with vacuum centrifugation for future MS analysis.

### MS analysis – proteomics

Dried samples were resuspended in 20 µl buffer A (94.875% H2O with 5% ACN and 0.125% FA) and 3 µg, as determined by microBCA assay (23235; Thermo Fisher Scientific), of each fraction or sample was loaded via autosampler with UltiMate 3000 HPLC pump, onto a vented Pepmap 100, 75 µm × 2 cm, nanoViper trap column coupled to a nanoViper analytical column (Thermo Fisher Scientific) with a stainless steel emitter tip assembled on the Nanospray Flex Ion Source with a spray voltage of 2,000 V. A coupled Orbitrap Fusion was used to generate MS data. Buffer A contained 94.875% H2O with 5% ACN and 0.125% FA, and buffer B contained 99.875% ACN with 0.125% FA.

### MS parameters

ion transfer tube temp, 300°C; Easy-IC internal mass calibration; default charge state, 2; cycle time, 3 s; detector type set to Orbitrap; 60K resolution; wide quad isolation; mass range, normal; scan range, 300-1,500 m/z; maximum injection time, 50 ms; AGC (automatic gain control) target, 200,000; microscans, 1; S-lens RF level, 60; without source fragmentation; and datatype, positive and centroid; MIPS set as on; included charge states, 2–6 (reject unassigned); dynamic exclusion enabled, with *n* =1 for 30- and 45-s exclusion duration at 10 ppm for high and low; precursor selection decision, most intense, top 20; isolation window, 1.6; scan range, auto normal; first mass, 110; and collision energy, 30%. For collision-induced dissociation (CID): detector type, ion trap; OT resolution, 30K; IT scan rate, rapid; maximum injection time, 75 ms; AGC target, 10,000; Q, 0.25; and inject ions for all available parallelizable time. For the total homogenate experiments, the chromatographic run was 4.5 h in total, per fraction, with the following profile of buffer B: 2% for 7 min, 2-7% for 1 min, 7-10% for 5 min, 10-25% for 160 min, 25-33% for 40 min, 33-50% for 7 min, 50-95% for 5 min, 95% for 15 min, and back to 2% for the remaining 30 min.

### MS proteomics data analysis and quantification

**Protein identification/quantification and analysis** were performed with the Integrated Proteomics Pipeline–IP2 (Integrated Proteomics Applications) using ProLuCID ^97,98^, DTASelect2 ^14,99^, Census, and QuantCompare. Spectral raw files were extracted into MS1 and MS2 files using RawConverter v1.0.0.0. The tandem mass spectra were searched against databases for their relevant species (UniProt mouse protein database downloaded on March 25, 2014). Searched spectra were matched to sequences using the ProLuCID/SEQUEST algorithm (ProLuCID v3.1) with 50 ppm peptide mass tolerance for precursor ions and 600 ppm for fragment ions. ProLuCID searches included all fully and half-tryptic peptide candidates that fell within the mass tolerance window and had unlimited miscleavages. Carbamidomethylation (+57.02146 D) of cysteine was considered as a static modification.

Peptide/spectrum matches were assessed in DTASelect2 using the cross-correlation score (XCorr) and normalized difference in cross-correlation scores (DeltaCN). Each protein identified was required to have a minimum of one peptide (−p 1) of minimal length of six amino acid residues. The false discovery rate (FDR) was set to 1% at the protein level for all experiments. Peptide probabilities and FDR were calculated based on a target/decoy database containing the reversed sequences of all the proteins appended to the target database ^100,101^. Each dataset was searched twice, once against light (^14^N) and then against heavy (^15^N) protein databases, as described previously ^14^. In the light searches, all the amino acid residues were considered to contain only ^14^N nitrogen, while in the heavy searches, all the amino acid residues were considered to contain only ^15^N nitrogen. After the results from ProLuCID were filtered using DTASelect2, the assembled search result file was used to obtain quantitative ratios between ^14^N and ^15^N using Census software ^102,103^.

LLPs were identified as previously described, with modifications ^17,18^. Briefly, for a protein to be considered long lived, it had to be identified in our heavy/light search by at least one long-lived peptide (^14^N-peptides for dynamic labeling experiments or ^15^N-peptides for two-generation labeling experiments). Peptide ratio measurements were filtered in Census based on a correlation threshold, and only peptides with correlation coefficients >0.5 were used for further analysis. For singleton analysis, we required the ^14^N/^15^N ratio to be >5.0 and the threshold score to be >0.5. Identified peptides were further filtered based on their average peptide enrichment, which was set to 0.9, and peptide profile score, which was set to 0.8. Proteins were identified as long lived only if they had more than three long-lived peptides that passed the above filtering. FA values were calculated according to the following formula: for ^15^N values, FA = 100 × [1/(1 + AR)]; for ^14^N values, FA = 100 – {100 × [1/(1 + AR)]}, where AR is area ratio.

## Data availability

All proteomics data generated or analyzed during this study are included in the manuscript and supporting files. Raw MS data has also been deposited at MassIVE under accession number MSV000102996.

## Acknowledgments

We thank members of the Bomba-Warczak and Savas laboratories for helpful discussions and critical reading of the manuscript. This research was supported by R21AG072343, R21HD098498 and S10OD032464 to J.N.S. E.B.W. was supported by the F32NS106812, K99NS126639, and R00NS126639. This work made use of the IMSERC (RRID:SCR_017874) MS facility at Northwestern University, which has received support from the Soft and Hybrid Nanotechnology Experimental (SHyNE) Resource (NSF ECCS-2025633), (NSF CHE-0923236), the State of Illinois, and the International Institute for Nanotechnology (IIN).

## Author Contributions

Conceptualization: E.B.W. and J.N.S. Methodology: E.B.W., M.H., B.O., and F.T. Data curation: E.B.W., M.H., N.R., Y.Z., B.O., and F.T. Formal analysis: E.B.W., M.H., N.R., Y.Z., S.Y., B.O., and F.T. Validation: E.B.W., M.H., N.R., Y.Z., S.Y., B.O., and F.T. Investigation: E.B.W., M.H., N.R., Y.Z., S.Y., B.O., and F.T. Visualization: E.B.W. and M.H. Writing - original draft: E.B.W. Writing - review and editing: E.B.W. and J.N.S. Supervision: J.N.S. Funding acquisition: E.B.W. and J.N.S.

## Competing Interests

The authors declare no competing interests.

## SUPLEMENT TABLES

**Fig. S1.**
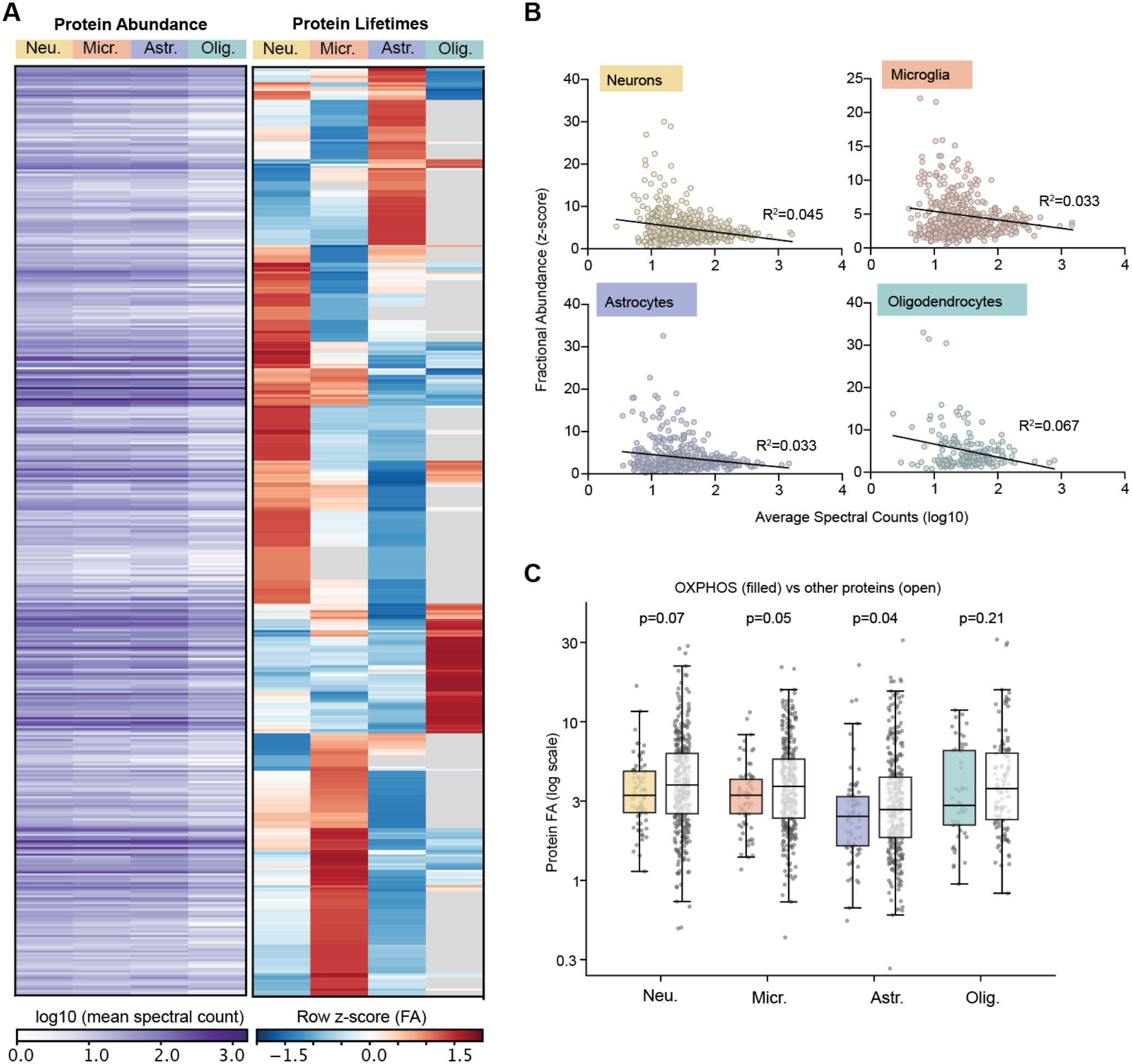
Protein lifetime is independent of abundance and differs between OxPhos, nuclear-encoded, and mtDNA-encoded proteins. **(A)** Heatmaps of protein abundance (log10 mean spectral count) and lifetimes (row z-score of genotype-mean FA) for all mitochondrial proteins quantified as long-lived proteins (n = 422 clustered; Ward linkage, Euclidean distance). Gray, not quantified. **(B)** FA versus average spectral count (log10); lines, ordinary least-squares regression; R² = 0.045, 0.033, 0.033, and 0.067 (neurons, microglia, astrocytes, oligodendrocytes). **(C)** FA of OxPhos (filled/colored) versus other mitochondrial proteins (open/white); boxes, median and interquartile range; whiskers, 1.5× interquartile range; two-tailed Mann–Whitney U test.

**Fig. S2.**
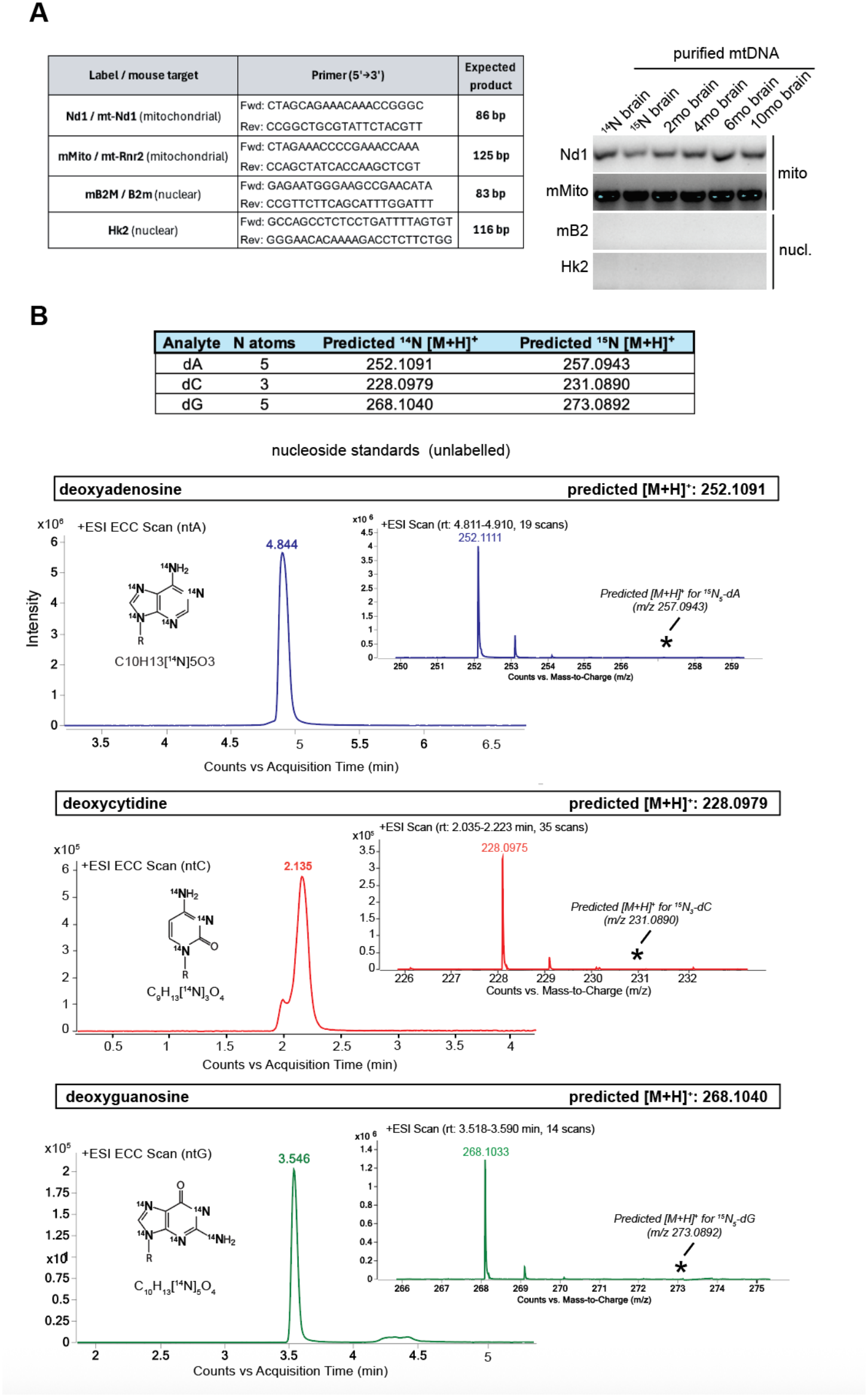
Purity of isolated mtDNA and LC-MS detection of deoxyribonucleoside standards. **(A)** PCR of purified mtDNA with primers for the mitochondrial targets mt-Rnr2 (16S rRNA; 125 bp) and mt-Nd1 (86 bp) and the nuclear targets B2m (83 bp) and Hk2 (116 bp), with primer sequences listed **(B)** Extracted ion chromatograms (EIC) and +ESI scans of unlabeled dA, dC, and dG standards (Sigma; 0.125 nM). Table, analyte, number of nitrogen atoms, and predicted [M+H]⁺ for the fully ¹⁴N and fully ¹⁵N isotopologues: dA, 5 N, m/z 252.1091 and 257.0943; dC, 3 N, m/z 228.0979 and 231.0890; dG, 5 N, m/z 268.1040 and 273.0892.

**Supplemental Table 1.** GFP detection in each MitoTag mouse. Peptide counts, spectral counts and NSAF values from the GFP and TOM22 searches are listed per mouse, with mouse line and sex. The main sheet holds the 22 mice with GFP spectral counts above TOM22 (Cx3CR1, n = 6; Syn1, n = 6; GFAP, n = 7; Olig2, n = 3).

**Supplemental Table 2.** Protein-level comparison of cell-type-specific (GFP-IC) and whole-brain reference (TOM22-IC) mitochondria for each MitoTag line. For every MitoCarta 3.0-annotated protein that passed the replicate-detection filter (Syn1, n = 672; Cx3CR1, n = 632; GFAP, n = 590; Olig2, n = 730), the table gives log₂ fold change (GFP-IC / TOM22-IC), paired t-test p-value, −log₁₀(p), mean spectral counts and per-mouse spectral counts.

**Supplemental Table 3.** Mitochondrial protein measurements transformed as 100−FA for 1,071 proteins, listed per mouse for 22 mice (GFAP, n = 7; Syn1, n = 6; Cx3CR1, n = 6; Olig2, n = 3). Group mean, SD and n are given for each cell type and for all mice combined.

**Supplemental Table 4.** Isotopologue abundances of deoxyribonucleosides hydrolyzed from purified mtDNA. For dA, dC and dG, the table gives the natural-abundance-corrected abundance (% of total isotopologue signal, [M+H]⁺) of the fully unlabeled isotopologue (M+0, all nitrogens ¹⁴N) and the fully labeled isotopologue (M+5 for dA and dG, M+3 for dC; all nitrogens ¹⁵N). Part A lists cell-type-specific GFP-IC mtDNA from ¹⁵N-labeled MitoTag mice, per sample (Syn1, n = 4; GFAP, n = 4; Olig2, n = 3). In Part A, M+0 is old and the fully labeled isotopologue is new (Fig. 4D). Part B lists whole-brain and liver mtDNA from born-heavy mice after 0, 2, 4, 6 and 10 months of ¹⁴N chase, per injection (46 injections). In Part B, the fully labeled isotopologue is old and M+0 is new (Fig. 5E–G). Blank cells were not measured or not included in the plots.

## Notes

ftp://

### Competing Interest Statement

The authors have declared no competing interest.

